# Illusory colors do not induce gamma waves in macaque primary visual cortex

**DOI:** 10.64898/2026.11.30.770224

**Authors:** Shashank Gouroju, Ankan Biswas, Sveekruth Sheshagiri Pai, Supratim Ray

**Author notes:** **Corresponding author:** Supratim Ray. **Competing financial interests:** The authors declare no competing financial interests.

## Abstract

Color perception heavily depends on context; even gray color appears reddish in the presence of an opponent (cyan) surround (e.g., Kitaoka’s tomato). Where in the visual pathway does sensitivity to illusory colors appear remains unknown. Since gamma oscillations (30-70 Hz) in primate primary visual cortex (V1) are highly color sensitive, we tested if gamma in V1 could be induced by illusory colors. We displayed images such that the color inside the receptive field (RFs) of V1 sites were always gray but appeared of different colors depending on the surround. We found that the induced gamma was not tuned to the illusory but the surround (opponent) color. Separate experiments revealed that surround color influenced both alpha and gamma rhythms from several degrees away from the RF center, but it was due to volume conduction rather than generated within the RF. These results suggest that V1 does not respond to illusory colors.

**Significance Statement:** Context strongly shapes visual perception, yet it remains unclear whether contextual information alone can drive activity in primary visual cortex (V1). We examined how surrounding color influences V1 responses using stimuli that provided no direct feedforward input to the receptive field, while in some cases inducing a color percept. Although surround color did not modulate neuronal firing rates, it influenced gamma-band activity in the local field potential. However, this effect disappeared after current source density (CSD) analysis, suggesting that it largely reflected volume-conducted activity rather than local synaptic processing. These findings suggest that contextual color information, in the absence of direct visual input, is insufficient to drive local V1 population activity.

## Introduction

The context/surrounding information plays an important role in perception. Identical sensory stimuli in different contexts can evoke distinct neural responses, leading to different perceptual experiences. In some cases, contextual influences can distort our perception of reality, giving rise to what are known as Illusions. One notable example is the well-known color illusion by Akiyoshi Kitaoka (1), in which an object (strawberry/tomato) appears reddish in the presence of an opponent (cyan) surround, even though there are no red pixels in the image. This phenomenon reflects the visual system’s capacity for color constancy (2), which is the ability to discount the chromatic properties of the illuminant or surround to maintain consistent object color percept across varying lighting conditions. The stage of the visual pathway at which color constancy arises remains debated, with proposed mechanisms ranging from purely retinal processes (3, 4) to cortical computations (5, 6), and some accounts suggesting contributions from both (7, 8).

One candidate locus is the primary visual cortex (V1), where neurons exhibit substantial contextual modulation. Prior studies have shown that V1 responses are shaped by diverse contextual factors, including contour formation (9), figure-ground segregation (10), surround interactions (11–13) and perceptual tasks (14, 15), demonstrating that even early visual areas integrate information beyond the classical receptive field (CRF). However, these and most other studies (5, 16) demonstrating color-related contextual effects in V1 have focused primarily on firing-rate modulation, leaving open the question of how population-level signals—such as local field potentials (LFPs)—represent contextual influences in color perception.

Different frequency bands of the LFP convey distinct aspects of neural population dynamics. In particular, Gamma band activity (30–70 Hz) is thought to arise from balanced interactions between excitatory and inhibitory neurons (17). Gamma in V1 is known to be highly sensitive to low-level stimulus features, including size, orientation, contrast, temporal frequency and spatial frequency for achromatic grating stimuli (18–25), as well as hue and saturation for chromatic stimuli (26–28). Given this sensitivity to color, gamma band activity provides a useful measure for examining whether LFP in early visual cortex represents illusory color. To test this, we recorded LFPs from V1 in two macaque monkeys while presenting stimuli that induced illusory color within the CRF of the recorded sites. We found that gamma activity in V1 was insensitive to the illusory color percept, yet strongly sensitive to chromatic information outside the CRF. Moreover, this surround-driven gamma exhibited a substantially larger spatial extent than firing-rate modulation, highlighting a notable influence of chromatic context on LFP in V1.

There is extensive literature on the spatial extent of surround modulation in V1 (11, 12), typically reporting changes in firing rates and proposing distinct cortical mechanisms such as lateral intracortical interactions for near-surround influences and feedback from higher-order visual areas for far-surround effects. Although some studies have examined surround modulation in LFPs (19, 29, 27), the spatial reach of these effects remains poorly characterized, particularly for chromatic surrounds. To address this gap, we recorded LFPs from V1 in two macaque monkeys while presenting chromatic stimuli at systematically varied spatial extents, enabling us to quantify how color information at increasing distances from the CRF influences neural responses.

## Results

We examined the sensitivity of gamma responses to illusory color in Experiment 1, where stimuli were presented in three conditions: *In*, *Out*, and *Illusion*, each with varying patch sizes and chromaticities (see Methods for details). In the *Illusion* condition, the chromatic context/surround induced the percept of its opponent color within the receptive field (RF). For example, a cyan hue (180°) surround, when added to a cartoon with red (0°) pupils produced an illusory percept of a reddish pupil even though the pupil was actually purely gray (Figure 1A). The bottom panels of Figure 1A show the centers of the RFs of the electrodes recorded, overlayed on the stimulus in the visual space. The cartoon was positioned such that the center of its left pupil aligned with the center of the RFs of the M1 and M2 electrode grids, respectively. Thus, the actual color inside the RF was always gray even though it appeared to have different colors depending on the surround (Figure 1B; third column).

**Figure. 1:**
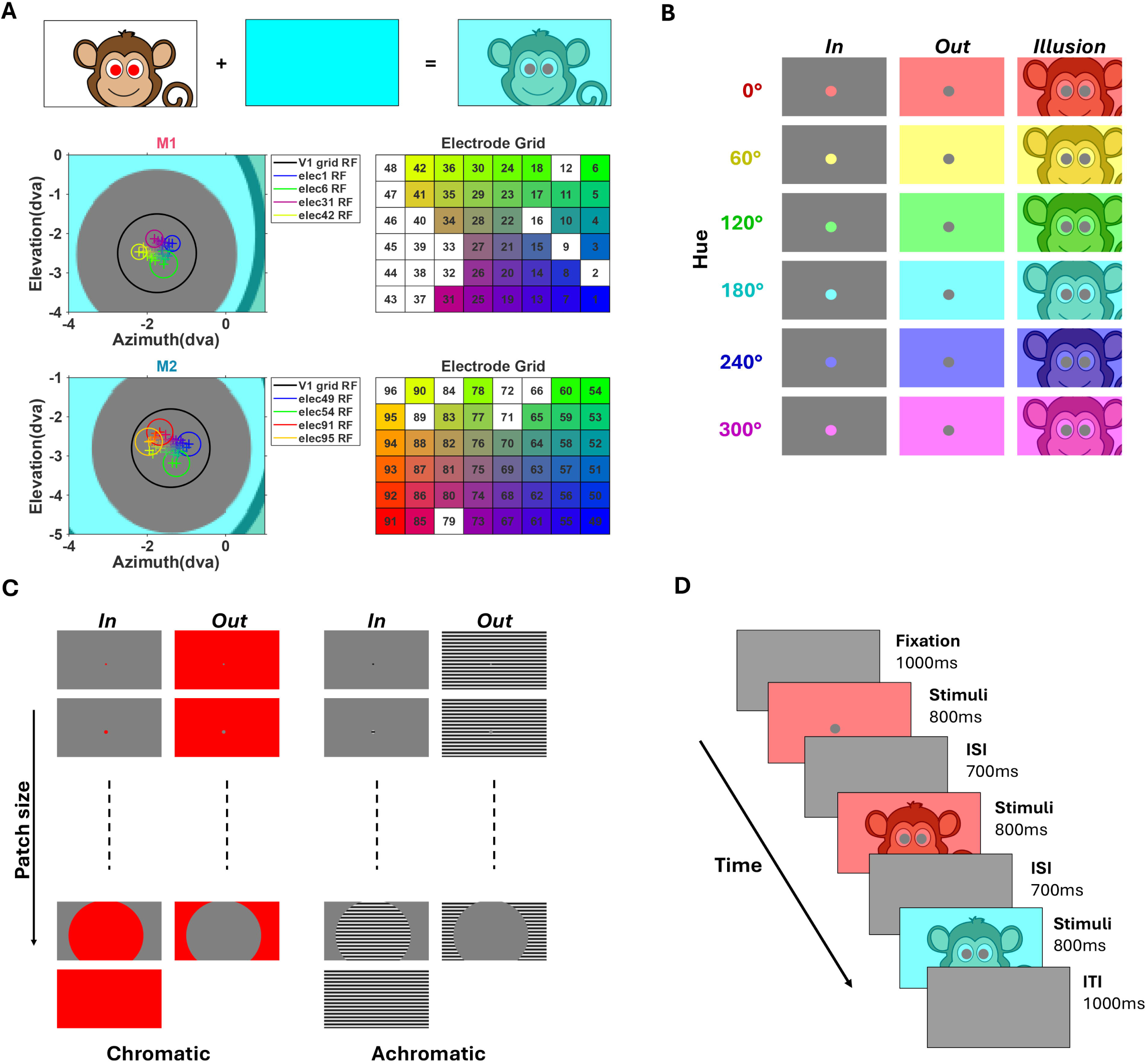
(A) The top row illustrates the generation of the Illusion stimuli: a filter is applied to a monkey cartoon with a red circular pupil using alpha-blending, producing a final image in which the pixel values of the pupil are physically gray but appear reddish. The next two rows show the electrode-center locations (+) in visual space (left), with marker colors corresponding to their physical grid positions (right). The black solid circle (1 dva for both M1 and M2; centered at [-1.75, -2.5] for M1 and [-1.4, -2.8] for M2) marks the receptive-field boundary of the entire electrode array in visual space (left). (B) Subset of stimuli (patch size 2 dva) used in Experiment 1. (C) Subset of stimuli used in Experiment 2. (D) Schematic of the trial structure for the passive-fixation task.

During illusory stimuli construction, the surround color was generated by the addition of a pure hue filter to white, which resulted in desaturated hues. To maintain stimulus comparability across conditions, the *In* and *Out* stimuli were therefore matched to the *Illusion* stimuli surround by using the same desaturated (saturation = 0.5) chromaticities (Figure 1B). Notice that the *Out* condition did not produce any illusory color inside the RF when the cartoon was not present (Figure 1B; middle column). Also, we note that the color in the *In* condition was simply chosen to the same as the surround color and may not exactly match the perceived illusory color in the *Illusion* condition. All three classes of stimuli were shown pseudo-randomly across trials (Figure 1D).

Although data were collected across multiple patch sizes, here we focus on the 2° visual angle (dva) condition. At this patch size, any chromatic information lay far beyond the electrode grid RFs (∼1 dva radius in both M1 and M2), ensuring that the *Out* and *Illusion* conditions contained no chromatic input within the RF. Consequently, any neural modulation observed in the *Illusion* condition could be attributed solely to contextual influences outside the CRF.

### Gamma is sensitive to chromatic information originating well outside the CRF

We observed some stimulus-driven spiking activity in the *In* condition, which was negligible in both *Out* and *Illusion* conditions (Figure 2, bottom). The spiking response was generally not strong for these desaturated color patches, although there was an onset response due to the difference in luminance between the pre-stimulus gray and the color patch. Although the spiking response was not salient, the *In* condition produced robust gamma responses, with the strongest activity observed for the Red hue (0°) stimulus (Figure 2), as reported previously (26). Notably, both the *Out* and *Illusion* conditions also generated some gamma band activity in M1 and M2 despite the absence of chromatic information within the RFs. If this gamma was due to illusory color, we expected it to peak for the 180° (cyan hue) condition (left panel) which generates an illusory reddish color in the RF. Instead, the gamma response was higher for the 300° and 0° (middle panels) conditions, suggesting that the gamma response was due to the actual (not illusory) color outside the RF.

**Figure. 2:**
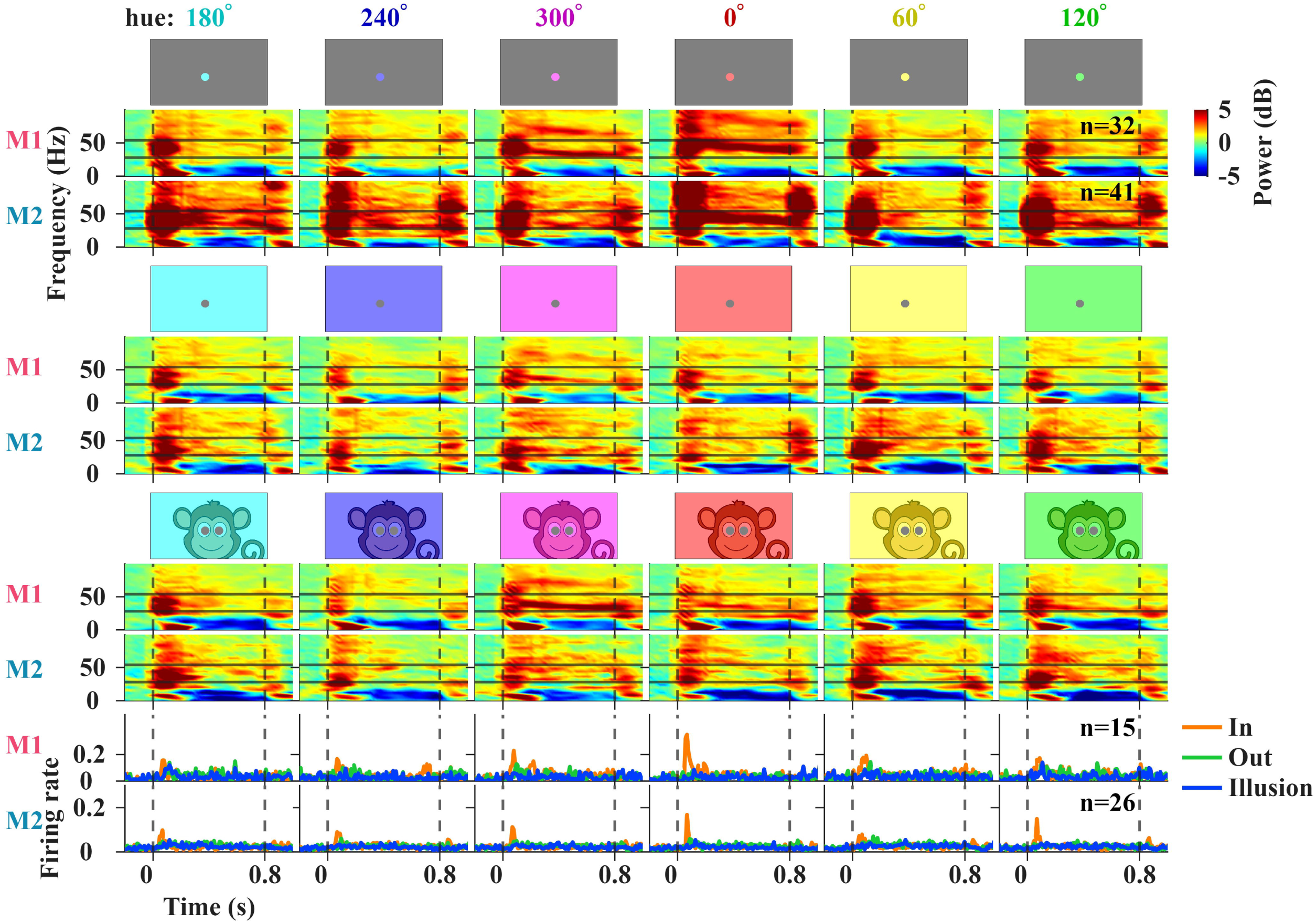
The time-frequency difference spectra and firing rate responses for the *In*, *Out*, and *Illusion* conditions (rows 1, 4, 7, respectively) are shown for the 2 dva patch size. The time-frequency difference spectra were averaged across 32 electrodes for M1 (rows 2, 5, 8) and 41 electrodes for M2 (rows 3, 6, 9). Firing rate responses (rows 10, 11) represent the average normalized (to the maximum of each unit) activity of 15 units in M1 and 26 units in M2. The dashed vertical lines mark the stimulus presentation window (0-0.8s). The solid horizontal lines denote the gamma-band frequency range used for quantitative analysis.

To characterize this quantitatively, we calculated the power in the gamma band (28-54 Hz, for both M1 and M2) and plotted it as a function of stimulus/context hue (Figure 3A). In the *In* condition, power in gamma band was strongest for the Red hue (0°) in both M1 and M2 (Figure 3A), consistent with (26), even though our stimuli were not fully saturated. In the *Out* condition, both M1 and M2 show increased gamma power relative to baseline, but only M1 showed a strong preference for Magenta hue (300°). In the *Illusion* condition, if gamma was due to the illusory color, gamma tuning curve would have shifted by 180° and peaked for the illusory red percept induced by the Cyan hue (180°) surround. Contrary to this prediction, gamma tuning in the *Illusion* condition closely matched that of the *Out* condition, again showing maximal responses for stimuli with a Magenta (300°) context in M1 (Figure 3A). To assess whether perceived color caused any systematic shift in gamma tuning, we computed correlations between the *Out* and *Illusion* tuning curves after circularly shifting one relative to the other (see Methods for more details). The highest correlation occurred at zero shift, and correlations dropped sharply, or became negative, when shifts were introduced (Figure 3B). Together, these results indicate that gamma oscillations are not tuned to the illusory color percept. Instead, gamma band activity remains strongly driven by chromatic information located well outside the CRF, even in the absence of corresponding spiking responses.

**Figure. 3:**
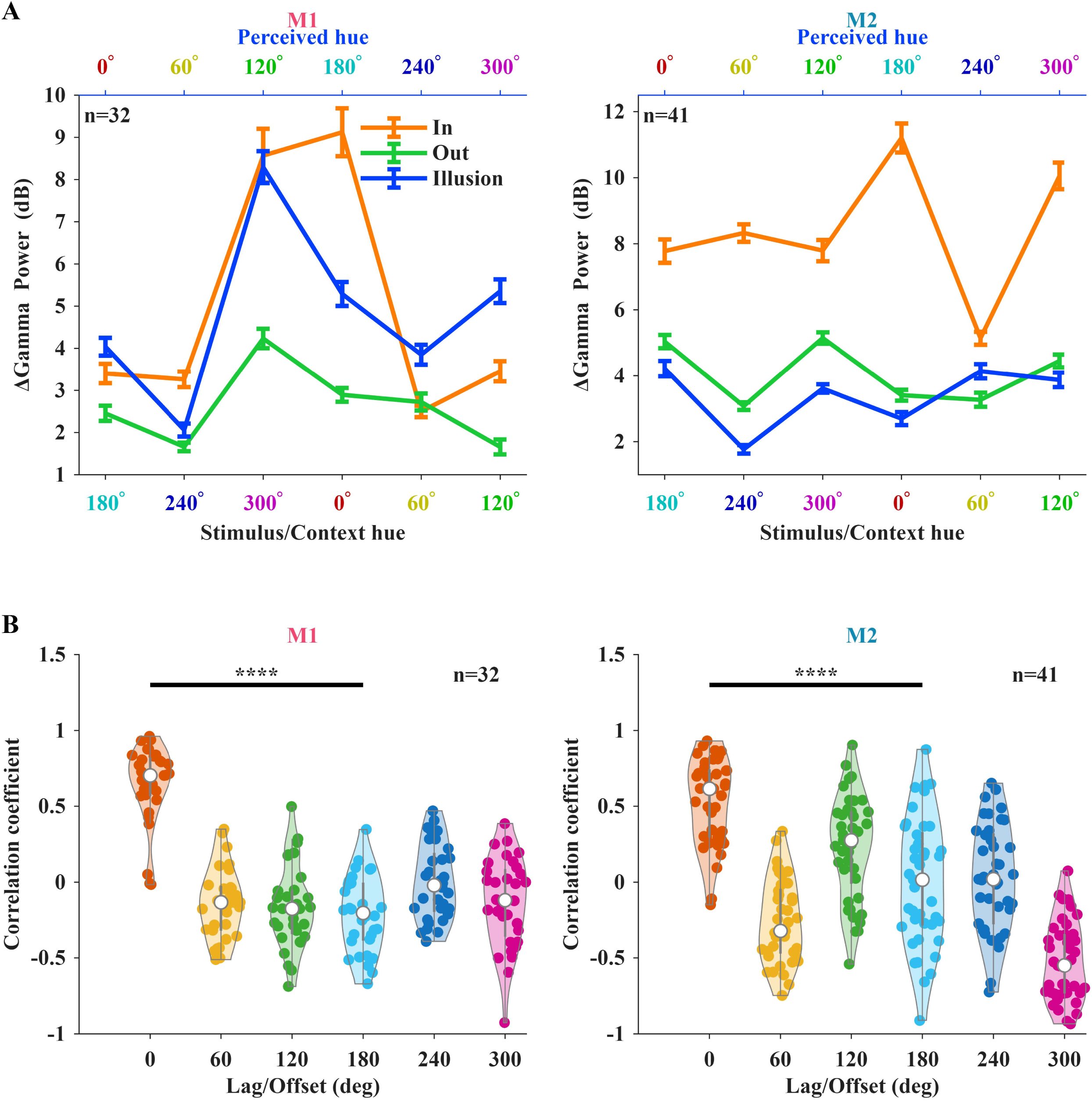
(A) Change in gamma power relative to baseline as a function of stimulus/context hue for the *In*, *Out*, and *Illusion* conditions (bottom axis), and as a function of perceived hue for the *Illusion* condition (top axis). Each data point shows the mean ± SEM across electrodes (M1: n = 32; M2: n = 41). (B) Correlation coefficient between the *Out* and *Illusion* gamma tuning curves shown in (A), plotted as a function of the lag between the two curves for each electrode. Correlations at 0° lag are significantly higher than those at 180° lag.

### Gamma seems to exhibit a substantially broader spatial extent than spiking responses

We conducted Experiment 2 to determine the spatial extent of gamma responses to contextual color by presenting annuli with a gray center of varying radii and surround of different hues or gratings (Figure 1C; see Methods for details). As expected, firing rates decreased systematically as the size of the central gray patch increased, and the driven responses disappeared once the patch exceeded the size of the electrode grid RFs (about 2 dva) in both M1 and M2 (Figure 4A, bottom). Surprisingly, in contrast to the firing rate profile, gamma band activity persisted even when the gray patch was substantially larger than the RF (Figure 4A, middle two rows). Clear gamma responses were observed for *Out* conditions with patch sizes up to 6 dva in M1 and 4 dva in M2. To quantify these effects, we measured gamma band power (35-65Hz) and firing rate during the stimulus period, normalized each to the 0.5 dva condition, and plotted them as a function of gray patch size. In both M1 and M2, gamma power decayed more slowly with increasing patch size than firing rate (Figure 4B). We fit exponential functions to the gamma power and firing-rate curves to estimate their respective decay constants (see Methods for more details). In both monkeys, the gamma power decay constants were significantly larger than that for firing-rate (M1: p=1.27e-08, tstat=6.93, dof=45; M2: p=2e-13, tstat=8.49, dof=99; Figure 4C), suggesting that gamma activity was influenced by contextual information over a much broader spatial extent than spiking responses. Note that in addition to gamma responses, low-frequency suppression was also observed for annuli with large gaps. Similar results were obtained when green/blue hues or achromatic gratings were used (Supplementary Figure 1).

**Figure. 4:**
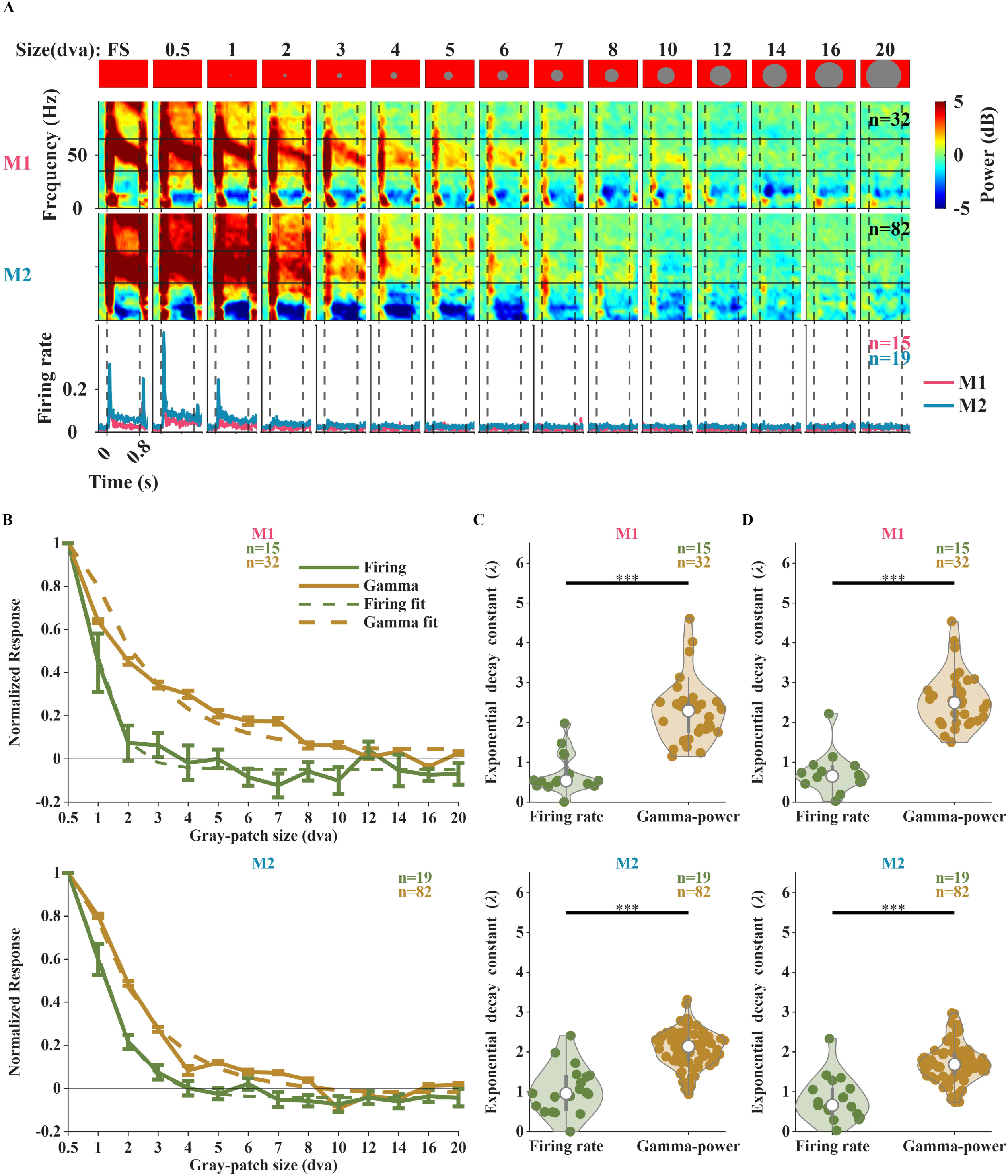
(A) The time-frequency difference spectra and firing rate responses for the Red hue stimulus shown across different gray-patch sizes (stimuli in row 1). The time-frequency difference spectra were averaged across 32 electrodes for M1 (row 2) and 82 electrodes for M2 (row 3). The firing rate responses (row 4) reflect the average activity of 15 units in M1 and 19 units in M2, normalized to each unit’s maximum firing rate. Black horizontal lines indicate gamma band limits used for quantitative analysis. The dashed vertical lines mark the stimulus presentation window (0-0.8s). The solid horizontal lines denote the gamma-band frequency range used for quantitative analysis. (B) Change in gamma power and firing rate relative to baseline plotted as a function of gray-patch size. For gamma power (top, solid traces), each data point shows the mean ± SEM across electrodes (M1: n = 32; M2: n = 82). For firing rate (bottom, solid traces), each data point shows the mean ± SEM across units (M1: n = 15; M2: n = 19). The responses are normalized to each electrode/unit’s response for 0.5 dva. The dashed traces show the exponential fits, with decay constants averaged across electrodes/units corresponding to the solid traces. (C) Comparison of the decay constants obtained from exponential fits to gamma power and firing rate data for individual electrodes/units. Statistical significance was assessed using a two-sample unpaired t-test. (D) Comparison of the decay constants obtained from exponential fits to gamma power, firing rate and pupil response data for individual electrodes/units. Statistical significance was assessed using a two-sample unpaired t-test.

There are two important caveats in these results. First, the color patches had difference luminance compared to pre-stimulus gray. Therefore, even though the patch around the RF center remained gray, the change in luminance elsewhere would have changed the pupil diameter, which could have produced a response in the LFP. Indeed, we found that the pupil diameter varied depending on the hue, with dilations for blue and contraction for green hues (Supplementary Figure 1; bottom panels for each monkey), and some differences across monkeys as observed previously ((26); see their Figure S4). To test whether the gamma response could be explained by variations in pupil diameter, we refit exponential curves using a multiple nonlinear regression that included both patch size and pupil response as predictors (see Methods). Importantly, the difference, in decay constants associated with patch size, remained significant (M1: p=1.56e-11, tstat=8.99, dof=45; M2: p=2e-11, tstat=7.55, dof=99) even after accounting for the effects of pupil response when fitting the exponential curves (Figure 4D).

### CSD Referencing eliminates the broad spatial spread of gamma

The second caveat is related to volume conduction: it is possible that the LFP response arose from the nearby neural population (which was stimulated by the surround stimulus) and recorded by the electrode due to volume conduction. We therefore repeated the analyses after computing the current source density (CSD; the 2-D Laplacian operator can be approximated by subtracting the average of the four neighboring electrodes, see Methods for details). In contrast to the LFP-based results, gamma power dropped sharply once the stimulus patch exceeded the RF size of the electrode grids (>1 dva) in both M1 and M2 (Figure 5A). Under CSD referencing, gamma power decayed at the same rate as firing rate with increasing patch size, eliminating the previously observed difference in spatial extent of gamma and firing rate (Figure 5B and C). Similar results were observed for other hues or achromatic gratings as well (Supplementary Figure 2).

**Figure. 5:**
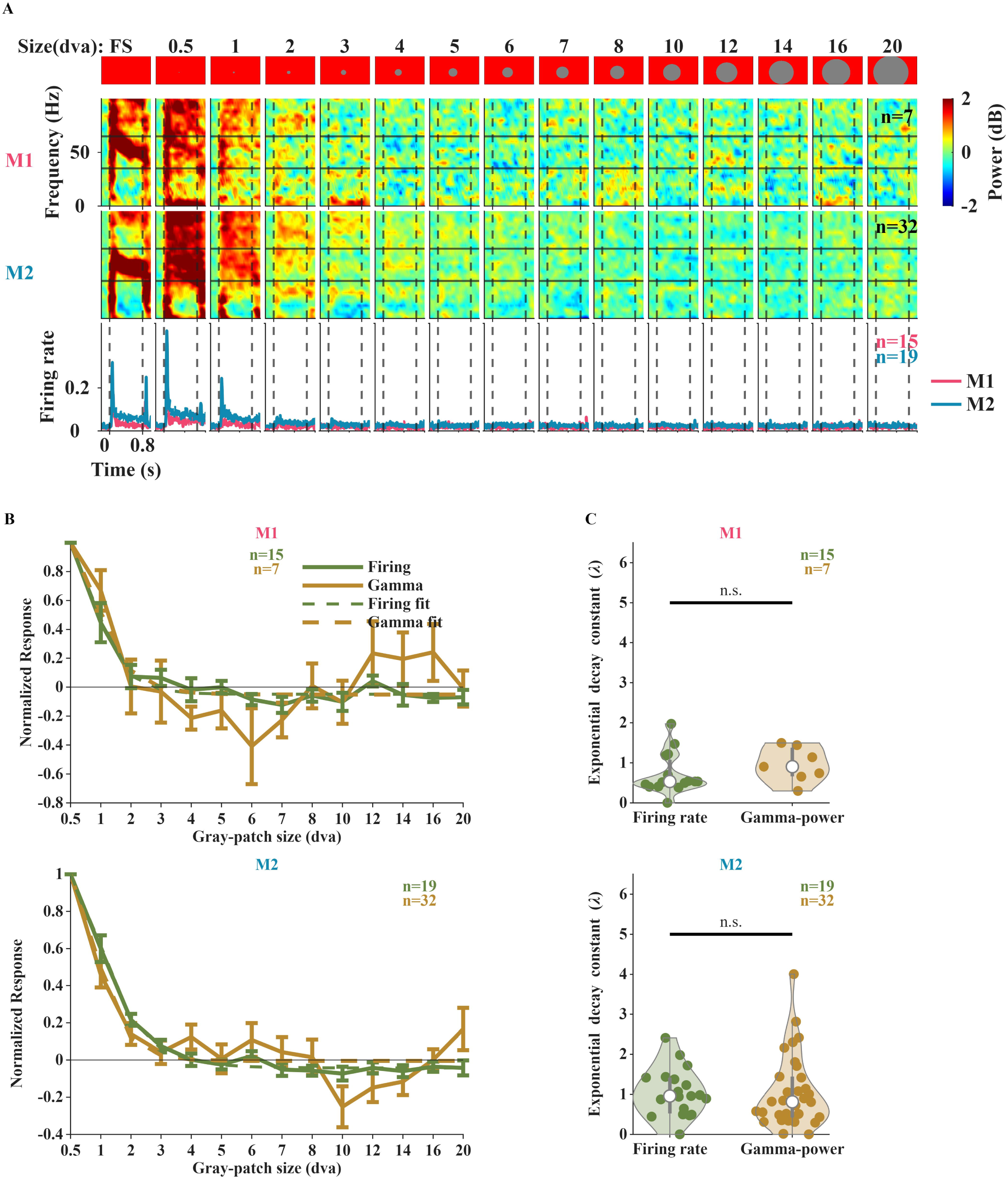
(A) The time-frequency difference spectra of CSD and firing rate responses for the Red hue stimulus were shown across different gray-patch sizes (stimuli in row 1). The time-frequency difference spectra were averaged across 7 electrodes for M1 (row 2) and 32 electrodes for M2 (row 3). The firing rate responses (row 4) reflect the average activity of 15 units in M1 and 19 units in M2, normalized to each unit’s maximum firing rate. Black horizontal lines indicate gamma band limits used for quantitative analysis. The dashed vertical lines mark the stimulus presentation window (0-0.8s). The solid horizontal lines denote the gamma-band frequency range used for quantitative analysis. (B) Change in gamma power and firing rate relative to baseline plotted as a function of gray-patch size. For gamma power (top, solid traces), each data point shows the mean ± SEM across electrodes (M1: n = 7; M2: n = 32). For firing rate (bottom, solid traces), each data point shows the mean ± SEM across units (M1: n = 15; M2: n = 19). The responses are normalized to each electrode/unit’s response for 0.5 dva. The dashed traces show the exponential fits, with decay constants averaged across electrodes/units corresponding to the solid traces. (C) Comparison of the decay constants obtained from exponential fits to gamma power and firing rate data for individual electrodes/units.

## Discussion

We investigated whether gamma oscillations in V1 are sensitive to illusory color by manipulating the perceived color of a gray patch using contextual cues. While chromatic stimuli presented within the receptive field (RF) strongly induced gamma, illusory color did not modulate this response. Specifically, when the gray patch was colored by the surrounding context, gamma tuning followed the physical hue of the surround rather than the illusory hue, indicating no evidence that gamma reflects perceived color. Furthermore, while gamma was elevated over a larger spatial region than spiking activity, this long-range effect was reduced following CSD referencing, suggesting that much of the recorded gamma originated from volume-conducted activity in the stimulated surround rather than local V1 circuitry.

### Illusory color signals are not reflected in V1 firing rates

Neurons in V1 do not merely respond to the physical stimulus within their classical receptive fields. Rather, their activity is also shaped by how that stimulus is perceptually interpreted. For example, V1 neurons exhibit stronger firing when an identical local stimulus is perceived as belonging to a figure rather than the background (30, 31). Likewise, color responses in V1 depend on perceived color, with over half of recorded neurons showing significant context-dependent shifts in color tuning (32). In contrast, we did not observe any reliable modulation of firing rates by perceived color (Figure 2, bottom). One possible explanation is that contextual feedback effects in V1 require concurrent feedforward activation within the receptive field. In both figure-ground and color-context studies, feedback likely acted to modulate responses that were already driven by direct visual input, as opposed to our study where the pre-stimulus background was isoluminant gray and stimulus had a gray patch of the same luminance inside the RF, thus producing no explicit visual input upon stimulus presentation. Thus, the absence of feedforward activation in our stimulus configuration may have reduced the impact of feedback on V1 firing. Interestingly, V1 neurons can respond to illusory contours even when no physical contour is present within the receptive field (9), indicating that feedback can sometimes generate responses in the absence of direct feedforward drive. Because illusory contours correspond to oriented edges, a feature which is highly represented in V1 compared to uniform patches (33), they may be particularly effective in recruiting V1 activity. Further, many of these studies used high-impedance electrodes to record single unit activity (SUA) and had stimulus features that were aligned to the selectivity of the recorded neuron, as opposed to our study where we mainly recorded multi-unit activity (MUA) which were often not strongly activated by the stimulus we used. Thus, the overall activation could be too weak to perceive any context dependent modulation. Therefore, while the lack of feedforward input may have contributed to the absence of perceived-color responses observed here, the available evidence does not support a definitive conclusion.

We note, however, that while our stimuli did not elicit strong firing and therefore could have missed potential contextual modulation in firing rates, these stimuli were well suited for testing the effect of illusory color on gamma oscillations. In V1, gamma is strongly induced by isoluminant patches even though they generate very weak firing, and reddish hues induce the strongest gamma even though the firing rate may be tuned to a different color (see Figure S1 of Shirhatti et al., 2018 and Figure S5 of Biswas et al., 2026 for a direct comparison of the tuning of spiking activity and gamma oscillations; the latter paper uses the same monkeys as used here). Therefore, for contextual modulation of gamma oscillations, these stimuli were appropriate.

### Surround color modulation of V1 firing

Surround stimuli can strongly influence neural responses in V1. Multiple mechanisms have been proposed to account for these effects, involving both near- and far-surround interactions (11, 12). While surround signals are often considered modulatory, they can also directly drive V1 activity. In mice, a feedback-mediated “second receptive field” allows surround stimuli to evoke responses even in the absence of direct stimulation of the classical receptive field (13, 34). In contrast, we did not observe a comparable contextual drive of firing rates by surround, either for color or gratings (Supplementary Figure 1). One possible explanation is differences in laminar sampling. Previous work showed that contextual drive is strongest in the superficial and deep feedback-recipient layers of V1 and weakest in layer 4 (13). Although our electrodes likely sampled neurons in layers 2/3 and upper layer 4, the precise laminar locations could not be definitively established. As a result, if a substantial proportion of recorded neurons were in layer 4, contextual effects may have been underestimated. Thus, the lack of firing-rate modulation observed here does not exclude context-dependent signaling elsewhere in V1.

### Contextual effects on Gamma

The gamma oscillations examined in this study correspond to narrow-band gamma, which is thought to arise from recurrent excitatory-inhibitory (E-I) interactions within local cortical circuits and reflect population-level network dynamics that emerge when the network receives sufficient excitatory drive (35, 36, 17). One proposed explanation of the color sensitivity is the anatomical organization of color pathways: L-M cone-opponent signals from the LGN project densely to layer 4Cβ, whereas S-cone signals reach V1 through sparser projections to layers 4A and 2/3 (37, 38). In addition, cells representing L-M cone signals are more numerous than those carrying other cone-opponent mechanisms within the retina (39). Together, these factors are likely to provide stronger excitatory drive for L-M signals and weaker drive for S-cone signals. Consistent with these observations, we also found stronger gamma responses for reddish hues (Figure 2). Potentially, illusory color could also arise from the modulation of these cone-opponent pathways by the surround (9). However, illusory color did not modulate gamma after accounting for its tuning for the surround color (Figure 3). A plausible explanation is that the illusory color stimulus provides insufficient excitatory drive within the receptive field to engage the recurrent E-I circuitry required for gamma generation. Thus, while illusory color may influence perceptual experience, it may not be strong enough to recruit the local network mechanisms that give rise to narrow-band gamma oscillations. Addressing this question would require a behavioral task to measure the perceived color (as experienced by the monkeys), which remains beyond the scope of this work.

Motivated by observing strong surround-color tuning of gamma oscillations, we examined the spatial extent of surround influences on gamma and compared it with that of firing rates, finding that gamma exhibited a substantially larger spatial extent for chromatic surrounds. Two aspects of these findings warrant further discussion.

First, the different effects of surround color on firing rates and gamma oscillations. Such dissociations are not unique to our study. In the context of surround-color modulation, a previous study (27) reported that gamma power was enhanced when the center and surround shared the same chromaticity and reduced when their colors differed. In contrast, firing rates showed the opposite pattern, being suppressed for matching center-surround colors and enhanced when the colors differed. Similar dissociations have also been observed for grating stimuli, where mismatches in orientation, spatial frequency, or phase weaken gamma oscillations while often slightly increasing neuronal firing (19, 40). Together, these findings suggest that firing rates and gamma oscillations reflect distinct aspects of cortical processing and need not vary in parallel.

Second, the larger spatial extent of gamma raises the question of whether the recorded oscillations were generated locally or reflected activity propagated from the surround through volume conduction. Although earlier studies suggested that V1 LFPs primarily originate within a few hundred micrometers of the recording electrode (41, 42), later studies have shown that unipolar LFPs can also contain volume-conducted signals from distant, synchronously active neuronal populations (43–45). The spatial extent of these signals depends on several factors, including the correlation of neural activity, frequency, and recording reference (46–48). Therefore, gamma generated by the large chromatic surround could contribute to the LFP recorded at the receptive-field location, even in the absence of a corresponding local response (49). Re-referencing the LFP using a discrete Laplacian, which approximates current source density (CSD) and attenuates volume-conducted contributions (50–53), reduced gamma power once the gray patch extended beyond the receptive field, mirroring the reduction observed in firing rates (Figure 5). These results suggest that the broader spatial extent of gamma in the unipolar LFP was largely attributable to volume conduction from surrounding stimulated regions rather than local gamma generation driven by distant chromatic stimulation.

### Predictive coding implications

Contextual modulation of neuronal responses has been interpreted within predictive coding frameworks, in which feedback signals from higher brain areas convey predictions about the input to lower brain areas, while feedforward signals convey the mismatch between the predicted and actual input (54). While the original predictive coding hypothesis postulated an increase in firing rates of recorded neurons for high prediction errors, later theories such as “predictive routing” suggested distinct frequency bands in the LFP dominating feedforward and feedback processing (55–57). This framework suggests that gamma and alpha oscillations correspond to feedback and feedforward signals, respectively, though the directionality of their power changes remains debated. The *Illusion* stimuli induce a prediction within the receptive field that conflicts with the actual sensory input, generating a prediction mismatch. But we found neither an increase in firing rate nor a significant change in gamma and alpha power (after accounting for volume conduction) with illusory color stimuli. This lack of response was also observed in the *Out* stimuli, where the spatial prediction would be for the RF to match its uniform surround, but is met with a gray center instead. In summary, both the *Illusion* and *Out* stimuli are examples of high prediction error but fail to elicit significant neural responses reported in previous studies. These observations are consistent with a recent finding that, despite similar stimulus predictivity, gamma response depended on the cone-opponent pathway, with strong responses to saturated L-M stimuli but minimal response to S-cone stimuli (26). Together, gamma appears to reflect the excitatory drive (L-M cone contrast) to the local circuit rather than prediction error, consistent with the idea that gamma reflects the degree of recurrent excitation–inhibition (E-I) engagement rather than a feedforward error signal.

## Materials and methods

### Animal preparation and training

All animal surgeries and experiments were reviewed and approved by the Institutional Animal Ethics Committee of the Indian Institute of Science. They were conducted in accordance with the guidelines approved by the Committee for the Purpose of Control and Supervision of Experiments on Animals (CPCSEA). Two adult bonnet macaques (M1: female, 15 years, ∼5.8 kg; M2: male, 17 years, ∼7.2 kg) were used in this study. Initially, a titanium headpost was surgically implanted over the anterior/frontal skull of the monkeys under general anesthesia. After recovery, the monkeys were trained to maintain fixation within 1.5° of a fixation spot for up to 4.8 s. Subsequently, each monkey underwent a second surgery in which a dual microelectrode array (Utah array, Blackrock) was implanted, one array in V1 and the other in V4. Each array consisted of 48 electrodes arranged in a 6 × 8 grid (1 mm length, 3-5 µm tip diameter, 400 µm inter-electrode spacing). In both monkeys, the V1 array was positioned ∼10-15 mm rostral to the occipital ridge and ∼10-15 mm lateral to the midline. We did not get any visual responses from the V4 array in M2; all analyses presented in this study focus on the V1 datasets from the two animals. Receptive fields of recorded V1 electrodes were located in the lower-left quadrant of the visual field relative to the fixation point (at an eccentricity of ∼2.6°-3.3° in M1 and ∼2.8°-3.5° in M2; Figure 1A).

### Experimental setup and data acquisition

The monkey was seated in a chair with its head positioned ∼50cm from an LCD display (BenQ XL2411, 1280 x 720 pixels resolution, 100Hz refresh rate). The display was gamma-corrected for the three primary colors and calibrated to a target luminance of 120 cd/m². The CIE xy chromaticity coordinates for the primaries and the D65 white point were as follows: red (0.644, 0.331), green (0.327, 0.607), blue (0.160, 0.062), and white (0.345, 0.358). Eye position and pupil diameter were recorded using an ETL-200 Primate Tracking System (ISCAN) sampled at 200 Hz. The display apparatus, eye-tracking system, and the animal were housed inside a dark Faraday enclosure lined with copper sheets to minimize external electrical interference. A MATLAB-based software tool, NIMH Monkeylogic, was used for stimulus presentation and behavior control. Neural signals were recorded using a 128-channel Neural Signal Processor (Cerebus, Blackrock Microsystems). The raw data was filtered online with a 0.3 Hz (first-order, analog, Butterworth) high-pass filter and a 500 Hz (fourth-order, digital, Butterworth) low-pass filter. The resulting signals were sampled at 2 kHz to obtain the local field potentials (LFPs). Moreover, to obtain multi-unit activity (MUA), the raw data were filtered online with a 250 Hz high-pass filter (first-order, analog, Butterworth) and a 7500 Hz low-pass filter (fourth-order, digital, Butterworth), followed by amplitude thresholding at ∼5 standard deviations of the mean. No additional offline filtering was applied to the LFP signals, and no spike sorting was performed on the MUA except for one session. In that session (Experiment 1 of M1), we performed spike sorting using the Spikesort toolbox (by SmithLab) to improve the signal-to-noise ratio of the recorded units.

### Experimental design and visual stimuli

The monkeys performed a passive fixation task in both experiments. At the start of the trial, a fixation dot was presented at the center of a gray background screen, and the animal was required to bring its gaze within 1.5° of the dot. Once fixation was acquired, the background was displayed for 1000 ms. This was followed by the presentation of three stimuli, each shown for 800 ms with a 700 ms inter-stimulus interval. If the monkey maintained fixation for the entire trial duration (4.8 s), a juice reward was delivered; otherwise, the trial was aborted. Stimuli were selected pseudo-randomly from the image set associated with each experiment.

The stimulus set for Experiment 1 included three conditions: *Illusory*, *Out*, and *In*. The *Illusory* stimuli were inspired by Akiyoshi Kitaoka’s color-illusion examples (1). To generate these stimuli, we began with a cartoon monkey whose pupils were rendered as circular patches in one of six different hues: Red, Green, Blue, Cyan, Magenta, and Yellow (Figure 1A). We then applied a filter by alpha-blending (alpha value 0.5) the image with the opponent color of the cartoon’s pupil. This procedure produced a final image in which the cartoon pupil’s pixels were physically gray, matching the background, but elicited an illusory color percept (Figure 1A, top row). The cartoon was positioned such that the center of the left pupil aligned with the center of the receptive field of V1 array. In the *In* condition, a colored patch was placed at the center of the receptive field of V1 array against a gray background. The *Out* condition has a flipped arrangement, with a gray patch at the center of the receptive field of V1 array and color elsewhere. All colors used in the *In* and *Out* conditions were desaturated hues resulting from alpha-blending fully saturated hues with white. Across categories, we varied the size of the pupils and the color/gray patches (1, 2, 3, and 4 dva radii for M1; 0.5, 1, 2, and 3 dva radii for M2). In total, Experiment 1 consisted of 72 unique stimuli. Both monkeys performed a single session for this experiment, with an average of 31 repetitions per stimulus for M1 and 15 repetitions per stimulus for M2.

For Experiment 2, the stimulus set has two categories: *In* and *Out*. These categories were analogous to those in Experiment 1, except that the colors used in this experiment were fully saturated hues. We used Red, Green, and Blue, as well as a high-gamma eliciting Grating as context. We spanned 14 different radii for the context/gray patch sizes: 0.5, 1, 2, 3, 4, 5, 6, 7, 8, 10, 12, 14, 16, and 20 dva. In addition, the *In* category included a full-screen variant in which the color/grating stimulus covered the entire display. In total, Experiment 2 consisted of 116 unique stimuli. M1 performed a single session with an average of 29 repetitions per stimulus. M2 performed two sessions, with average repetitions per stimulus of 17 and 15, respectively.

### Receptive field mapping and electrode selection

We ran a receptive field mapping protocol over multiple days to estimate the receptive fields of individual electrodes. In this protocol, a small grating stimulus (0.3 dva) was presented at each location of a rectangular grid (14 × 17 for M1 and 10 × 10 for M2). Each stimulus was displayed for 200 ms with no inter-stimulus interval. The gratings had a spatial frequency of 2 cycles per degree (cpd) and were displayed at full contrast with four orientations (0°, 45°, 90°, and 135°). Receptive-field centers and sizes were estimated by fitting a 2D Gaussian to the minimum value of the evoked LFP responses. For LFP analysis, we selected electrodes that exhibited a stable receptive field center in at least half of the sessions and had receptive field sizes between 0.1 and 0.5 dva. Electrodes with impedances below 100 Ω (for both monkeys) or above 2500 kΩ (M1) or 3000 kΩ (M2) were excluded. Applying these criteria yielded 32 electrodes for M1 and 41 electrodes for M2 (Figure 1A).

For firing rate analysis, units were selected if they had a firing rate of at least 1 spike/s during the stimulus period (250 to 750 ms), showed an absolute change in firing rate of at least 1 spike/s from the baseline period (-500 to 0 ms) to the stimulus period, and met the signal-to-noise ratio (SNR) thresholds of 1.2 for M1 and 1.5 for M2. Applying these criteria yielded 15 units for M1 (1 session) and 26 units for M2 (1 session) in Experiment 1, and 15 units for M1 (1 session) and 19 units for M2 (2 sessions) in Experiment 2.

### Data Analysis

All data analysis was performed in MATLAB using custom-written code, along with several external toolboxes. Trials were discarded whenever excessive electrical or motion artifacts were present, identified by LFP amplitudes exceeding six standard deviations from the mean. Across all experiments, fewer than 2% of trials were removed for each monkey. Spectral analysis was performed using the multitaper method using functions provided in the Chronux toolbox for MATLAB. For the analyses, the stimulus period was defined as 250–750 ms, and the baseline period as −500 to 0 ms relative to stimulus onset.

#### Gamma Power

For each electrode, we first computed the trial-averaged power spectral density (PSD) for each condition during both the stimulus and baseline periods. Gamma-band power in stimulus or baseline period was obtained by summing the PSD values within the gamma frequency range, yielding *Power_stimulus_* and *Power_baseline_* for that condition. To reduce condition-specific baseline variability and enable consistent comparisons across stimulus conditions, we used a common baseline (*Power_baseline_ave_*) defined as the average of *Power_baseline_* across all stimulus conditions. Finally, the change in gamma power (in dB) for each condition was then calculated using the following equation:

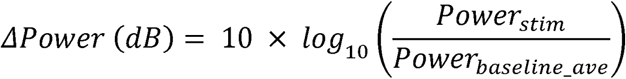

#### Time-Frequency Difference Spectra

For each electrode, we first computed the trial-averaged time-frequency log power spectrum for each condition. This was performed using a moving window of 250 ms duration and a step size of 25 ms, resulting in a frequency resolution of 4 Hz. Subsequently, we averaged the spectrum across the baseline period to obtain condition-specific baseline power as a function of frequency. This baseline power was then subtracted from the original spectrum to yield the condition-specific time-frequency difference spectrum.

#### Correlation coefficients

For each electrode, the similarity between the two gamma-power tuning curves (*Out* and *Illusion*) was quantified using the Pearson correlation computed from their corresponding power values. Each tuning curve contained six data points, one for each hue arranged on an angular scale. To determine whether the tuning curve for the *Illusion* condition was shifted relative to the *Out* condition, we introduced an angular lag by circularly shifting the six power values of the *Illusion* tuning curve and recomputed the correlation at each shift.

#### Fitting Exponentials

Exponential functions were fit to the gamma-band power versus context/gray patch size and to the firing rate versus context/gray-patch size to estimate the decay rate of the neural responses. The equation used for fitting was:

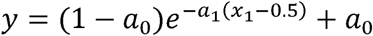

where *y* denotes the neural response and *x*_1_ the patch size. Before fitting, responses from each electrode were normalized to the response obtained at the 0.5 dva gray-patch condition. Hence, the exponential function has a fixed intercept of 1 at *x*_1_ = 0.5; the parameter *a*_0_ specifies the horizontal asymptote and 1/*a*_1_ the decay rate. Curve fitting was performed using MATLAB’s built-in *fitnlm* function.

To examine whether pupil diameter contributed additional explanatory power, we extended the model by including a second predictor *x*_2_ corresponding to pupil size. The following equation was used:

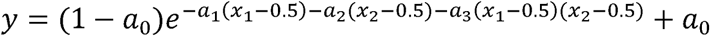

Before fitting, pupil responses were also re-centered relative to the 0.5 dva condition. This multiple nonlinear regression was also fit using MATLAB’s fitnlm.

#### Current Source Density (CSD)

The CSD-referenced voltage for each electrode in the 2D microelectrode array was computed by subtracting the mean voltage of four neighboring electrodes separated by 400 µm. CSD referenced voltage at coordinate (x, y) of a particular electrode is given by

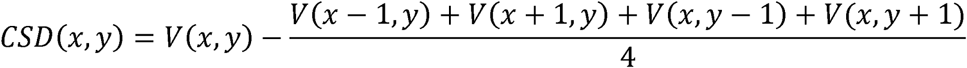

The analysis was restricted to electrodes that had four good neighboring electrodes. This resulted in 7 and 16 usable electrodes for M1 and M2, respectively.

## Acknowledgements

We thank Niloy Maity for assistance in recordings and Copilot for assistance in polishing the text.

## Supplementary Material

**Supplementary Figure 1:**
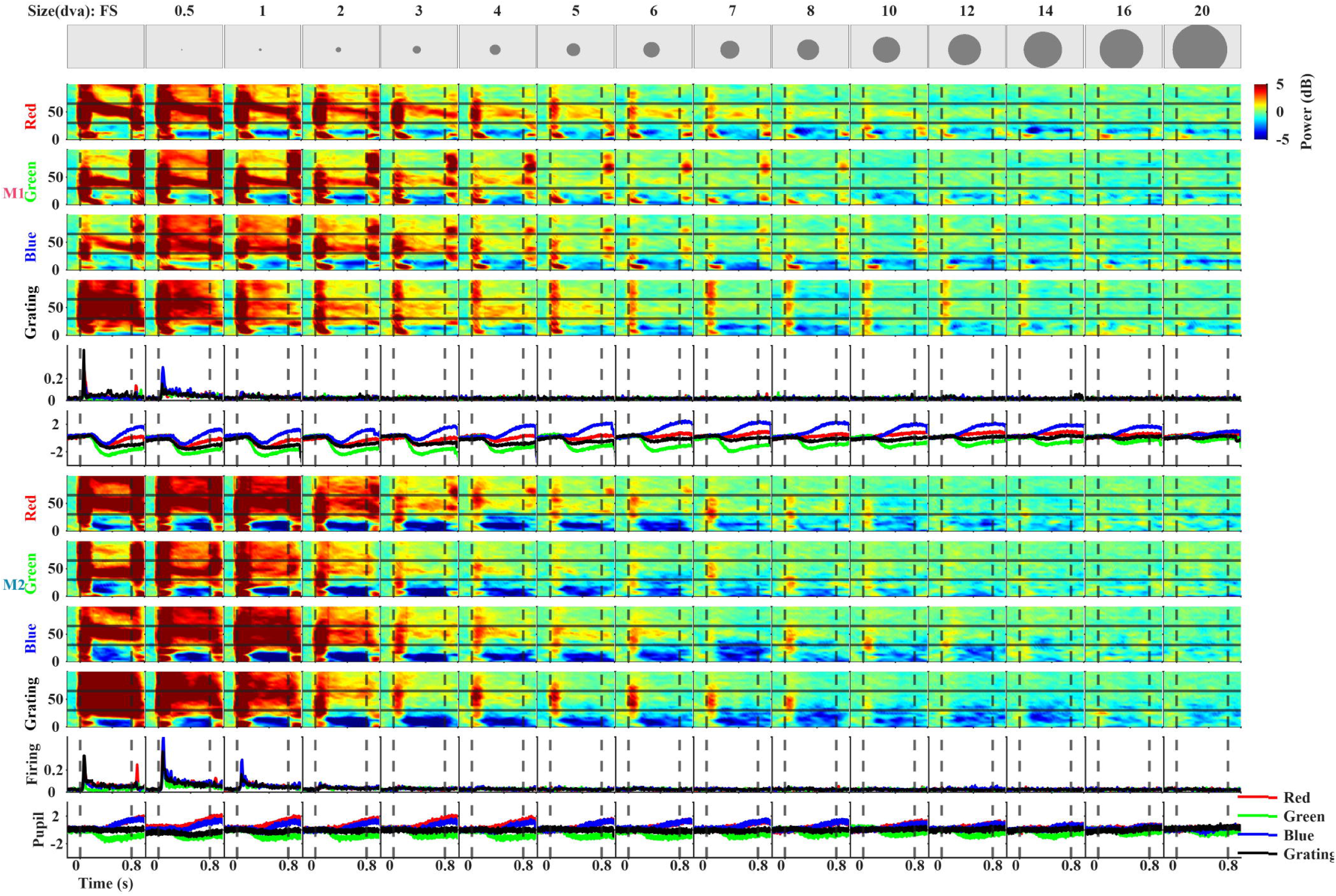
The time-frequency difference spectra and firing rate responses for the *Out* condition are shown for different chromatic and achromatic stimuli across multiple patch sizes. The time-frequency difference spectra were averaged across 32 electrodes for M1 (rows 2-5) and 82 electrodes for M2 (rows 8-11). Firing rate responses (rows 6, 12) represent the average normalized (to the maximum of each unit) activity of 15 units in M1 and 19 units in M2. Pupil responses (rows 7, 13) represent the z-score normalized pupil diameter signal. The dashed vertical lines mark the stimulus presentation window (0-0.8s). The solid horizontal lines denote the gamma-band frequency range used for quantitative analysis.

**Supplementary Figure 2:**
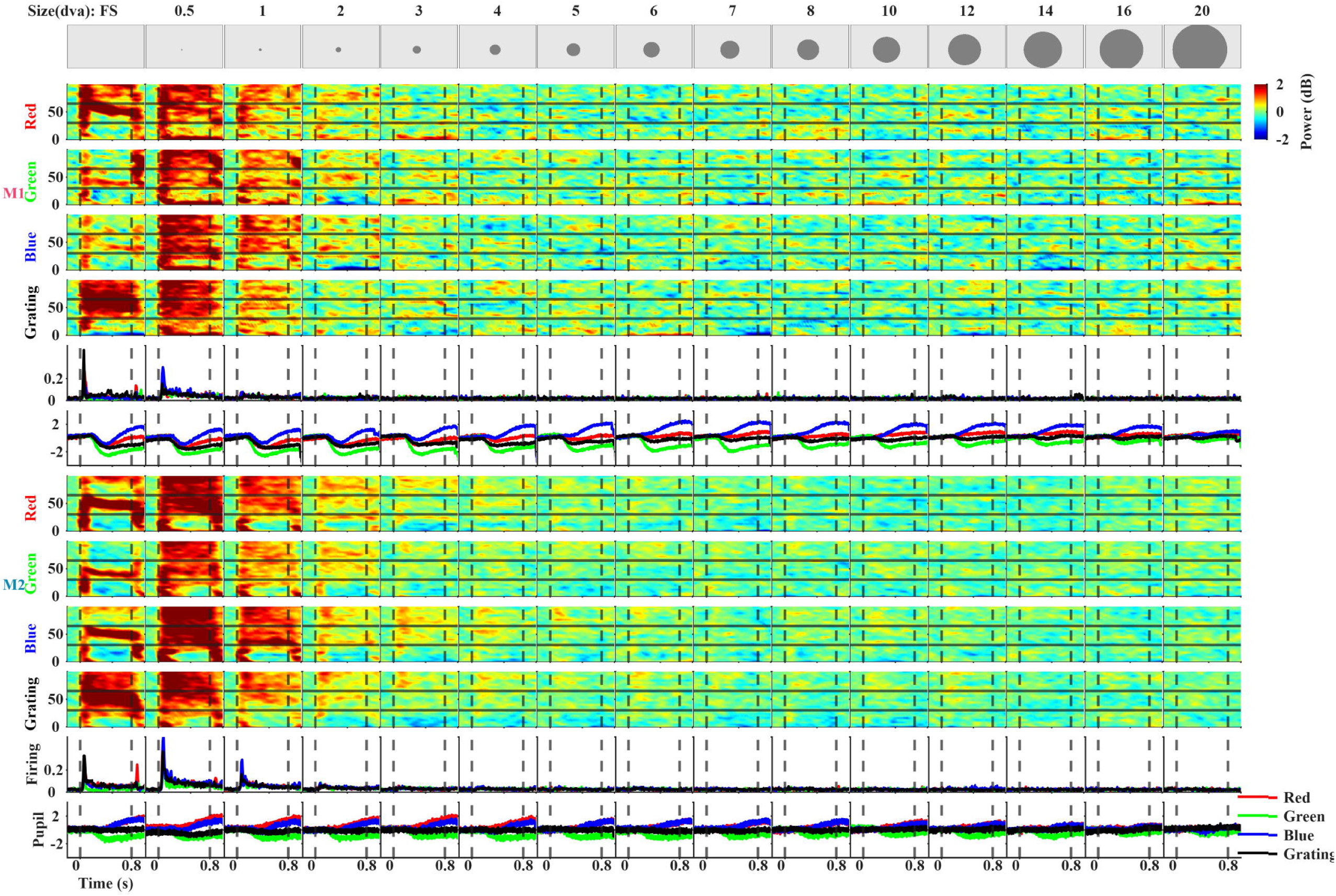
The time-frequency difference spectra of CSD and firing rate responses for the *Out* condition are shown for different chromatic and achromatic stimuli across multiple patch sizes. The time-frequency difference spectra were averaged across 7 electrodes for M1 (rows 2-5) and 32 electrodes for M2 (rows 8-11). Firing rate responses (rows 6, 12) represent the average normalized (to the maximum of each unit) activity of 15 units in M1 and 19 units in M2. Pupil responses (rows 7, 13) represent the z-score normalized pupil diameter signal. The dashed vertical lines mark the stimulus presentation window (0-0.8s). The solid horizontal lines denote the gamma-band frequency range used for quantitative analysis.

